# Multiple genetic routes underlie tolerance to continuous light-induced chlorosis in tomato

**DOI:** 10.64898/2026.11.29.769959

**Authors:** Hila Harat, Noga Glanz-Idan, Fabrizio Mafessoni, Cathy Melamed-Bessudo, Avraham A. Levy

## Abstract

Continuous light has the potential to enhance crop productivity and reduce electricity use in indoor farming. Yet many plant species, including tomato, develop photodamage symptoms such as chlorosis under prolonged illumination, thereby limiting growth and restricting the practical application of continuous-light cultivation. Although individual genes have been reported to affect sensitivity to continuous light in different tomato species, the full genetic basis of this trait remains poorly understood. Here, we investigated the genetic basis of tolerance to continuous light-induced chlorosis (CLIC) in tomato by phenotyping diverse mapping populations and mutants, and using transcriptomic analyses. Screening of 248 tomato accessions from a worldwide tomato diversity panel under continuous light revealed extensive natural variation and a distribution of chlorosis severity, consistent with a complex trait. Using a genome-wide association analysis, and quantitative trait locus mapping in an introgression population, together with transcription profiling of tolerant and sensitive tomato lines, we identified multiple loci and candidate genes associated with tolerance to CLIC. Distinct genomic regions contributed to tolerance in different genetic backgrounds, indicating that multiple genetic strategies can underlie symptom mitigation. Comparative growth analyses further revealed that while some genotypes maintained symptom-free leaves under continuous light, this did not result in increased biomass accumulation relative to the extended photoperiod. Together, our results demonstrate that tolerance to CLIC in tomato arises through multiple genetic routes and does not inherently confer enhanced growth. We have identified new candidate genes and loci, establishing a basis for future studies of plant responses to prolonged illumination.

## Introduction

In recent years, food security has been receiving growing attention. As the world’s population expands, the need for food rises while arable land per person continues to decline (Eichelsbacher et al., 2025; Potapov et al., 2021). To meet future demand, we must turn to production systems that use far less land and can withstand climatic extremes (Beacham et al., 2019). Vertical farming (VF) is a form of controlled-environment agriculture in which crops are cultivated indoors in stacked layers under controlled light, temperature, CO₂, and nutrient regimes, typically within buildings (Lovat et al., 2025; Miserocchi & Franco, 2025). By growing upward, these systems can deliver yields 10 times higher per square □ meter than open-field agriculture (Orsini et al., 2020). Because production is decoupled from the weather, crops can be harvested year-round and remain largely unaffected by storms or drought (Beacham et al., 2019). By minimizing resource losses, reducing biotic stress, and shortening supply chains, vertical farming offers a highly efficient production system. These advantages position vertical farming as a promising strategy for increasing global food supply without further expansion of agricultural land (Beacham et al., 2019; van Delden et al., 2021; Van Gerrewey et al., 2021).

Despite these advantages, vertical farming still faces significant challenges, foremost among them a high energy demand. Indoor facilities rely on energy-intensive LED lighting and precise climate control, both of which increase operating costs (Lovat et al., 2025). At present, only a handful of crops are well-suited to VF, so production is dominated by lettuce and other leafy greens (Miserocchi & Franco, 2025). To expand the range and keep operations profitable, new varieties that remain compact, perform well under lower light, and mature quickly are needed (Yu et al., 2025). Current research therefore follows two main tracks, optimizing environmental parameters such as light intensity, photoperiod, and daily light integral (DLI) to maximize productivity, and breeding or selecting crop lines specifically adapted to controlled environment agriculture to boost yields while reducing costs (Miserocchi & Franco, 2025).

A proposed strategy to improve energy-use efficiency and maximize productivity in VF is cultivation under continuous light (CL). Because plant biomass usually scales with the DLI (Kelly et al., 2020), extending the photoperiod allows the target DLI to be met at a lower photosynthetic photon-flux density (PPFD) (Lanoue et al., 2022), reducing peak electrical demand and cooling requirements (Velez-Ramirez et al., 2012). Continuous light has therefore been suggested as an attractive approach for controlled-environment agriculture and has been shown to increase biomass in several crops, including lettuce, rocket, amaranth, and basil, as well as in simulated continuous light-tolerant tomato, where yield gains of over 20% have been predicted (Arthur et al., 1930; Kelly et al., 2020; Lanoue et al., 2022; Meng & Severin, 2024; Proietti et al., 2021; Velez-Ramirez et al., 2012).

However, a number of crops are prone to CL-induced injury. Tomato readily develops chlorosis and leaf epinasty, while potato exhibits chlorosis and growth inhibition (D. M. Pham & Chun, 2020; Tibbitts et al., 1990). Similar leaf chlorosis and photosynthetic decline have been documented in eggplant and onion (Murage, Watashiro, et al., 1996; Van Gestel et al., 2005). Several hypotheses have been proposed to explain sensitivity to continuous light, including increased photooxidative stress resulting from sustained light exposure, disruption of circadian regulation, imbalances in source-sink relationships due to carbohydrate overaccumulation, and prolonged activation of photoreceptor signaling pathways (Shibaeva et al., 2023; Velez-Ramirez et al., 2011). Despite these hypotheses, the underlying mechanisms of CL-induced injury remain poorly understood. Because tomato is both a high-value crop and a prime candidate for vertical farming yet highly susceptible to CL-induced injury, its responses to prolonged illumination have been extensively studied. CL injury develops rapidly and is strongly modulated by environmental conditions, including temperature cycling, light intensity, and photoperiod structure, highlighting that CL sensitivity in tomatoes arise from multiple interacting processes (Arthur et al., 1930; Haque et al., 2015, 2017; Marie et al., 2024; Matsuda et al., 2016; D. M. Pham & Chun, 2020; M. D. Pham et al., 2019). Moreover, chlorosis and epinasty were shown to be differentially affected by light spectrum, suggesting that these phenotypes can be at least partially uncoupled (M. D. Pham et al., 2019).

Evidence for natural tolerance to continuous light has been observed primarily in wild tomato relatives rather than in cultivated *Solanum lycopersicum*, whereas modern cultivated tomatoes rapidly develop chlorosis and epinasty, with the notable exception of the heirloom cultivar ‘Sub-Arctic Plenty’, which displays tolerance similar to wild accessions (Haque et al., 2015; Velez-Ramirez et al., 2014). Understanding the genetic basis of this tolerance may enable the development of VF-adapted cultivars through targeted breeding or genome editing of candidate genes.

Genetic analysis of introgression lines derived from wild tomato species identified a tolerance-associated region on chromosome 7, and subsequent comparative genomic and transcriptomic analyses highlighted Chlorophyll A-B Binding Protein 13 (*CAB13*) as a candidate gene (Velez-Ramirez et al., 2014). *CAB13* was downregulated under continuous light in sensitive genotypes, and all sensitive lines shared a deletion in its promoter, while functional silencing of *CAB13* abolished tolerance in otherwise tolerant backgrounds. However, several observations indicate that *CAB13* alone cannot account for continuous light tolerance. ‘Sub-Arctic Plenty’ remains symptom-free despite carrying the same promoter deletion found in sensitive cultivated lines, suggesting the involvement of additional genetic factors (Velez-Ramirez et al., 2014). Moreover, because the genetic evidence for this locus was obtained from introgression lines derived only from wild tomato species, additional loci may contribute to tolerance across broader tomato germplasm. Together, these findings suggest that the full genetic basis of continuous light tolerance in tomato remains to be discovered.

To further investigate the genetic basis of CL tolerance, we focused on continuous light-induced chlorosis (CLIC), one of the most visible and widely reported symptoms of injury in tomato and other plant species under prolonged illumination. Chlorosis reflects chlorophyll loss and reduced photosynthetic capacity under continuous light and can ultimately impair carbon assimilation, plant growth, and productivity (Croft et al., 2017). Because CLIC may be at least partially uncoupled from other CL-induced symptoms, focusing on a single, well-defined trait may reduce phenotypic noise and improve the detection of genetic associations. We first performed QTL mapping in a wild-derived *S. pennellii* introgression population to test whether reduced CLIC in this background maps to previously reported or novel loci. We then used CAB13 knockout mutants to evaluate whether this candidate gene is sufficient to explain CL responses in cultivated tomato backgrounds. Finally, we conducted GWAS and transcriptomic analyses in cultivated tomato accessions to identify additional loci and molecular responses associated with natural variation in CLIC.

## Materials and Methods

### Plant Material

#### BILs population

The backcross introgression line (BIL) population was developed from a cross between the inbred line cv. LEA (*S. lycopersicum*) and the wild *S. pennellii* LA5240 in the laboratory of Prof. Dani Zamir (Faculty of Agriculture, Hebrew University of Jerusalem) and consists of approximately 1500 BC □ F □ lines, each containing on average 87.5% of the cultivated genome and 12.5% of the wild genome (Torgeman et al., 2024). Genotyping was performed using Single Primer Enrichment Technology (SPET), yielding ∼8000 markers spanning the genome, with positions mapped relative to the SL2.5 tomato reference genome. For screening, we used a panel of 50 BILs that collectively cover the entire *S. pennellii* genome. Seeds were provided by NewBreed Ltd.

#### *Solanum Lycopersicum* core collection

For the GWAS and MARS-seq panel, subsets from a core tomato collection comprises a broad representation of genetic diversity across *Solanum lycopersicum* and its close relative *S. pimpinellifolium* were used. Whole-genome sequencing data for this collection have been previously published (Tieman et al., 2017). From this collection, seeds for 248 accessions were provided by Prof. Yariv Brotman (Department of Life Sciences, Ben-Gurion University of the Negev, Beersheba, Israel), which were screened for CLIC tolerance. A complete list of accessions used is provided in Supplementary Table 5.

#### CRISPR mutants

CRISPR/Cas9-mediated knock-out lines were generated in two distinct *S. lycopersicum* genetic backgrounds: M82 and line 134. M82 is a well-established edible tomato cultivar. Line 134 was developed in our lab by crossing the miniature cultivar Micro-Tom with an heirloom variety to combine a compact growth habit with improved fruit quality. Following six generations of self-fertilization, a nearly homozygous line was established.

### Growth Conditions

All experiments were conducted in controlled-environment growth chambers equipped with Plantalux XX35W LED SMD horticulture lamp, including an additional 10% far red. Across all setups, plants were cultivated in trays containing 18 plants per tray, each in 0.2-liter pots filled with a garden soil mix supplemented with 30% perlite and Osmocote™ slow-release fertilizer (Even Ari). Watering was performed manually according to plant needs. Growth conditions were standardized, with a constant temperature of 25 °C, a stable CO₂ concentration, and a stable relative humidity. Two photoperiod regimes were used: a continuous light (CL) treatment providing 24 h of light per day, and a control treatment of 18 h light / 6 h dark. Light intensity was 350 µmol m⁻² s⁻¹ PPFD for all experiments except BIL phenotyping, which was conducted at 170 µmol m⁻² s⁻¹ PPFD as we optimized for that population.

### QTL Mapping with *S. pennellii* BILs

To validate contrasting responses to CL, the parental lines LEA and *Solanum pennellii* LA5240 were grown under CL and a control photoperiod at two light intensities (170 and 350 µmol m⁻² s⁻¹ PPFD), with four biological replicates per treatment. Plants were grown for five weeks, and chlorophyll content was estimated using a portable chlorophyll meter SPAD-502 Plus (Konica-Minolta, Inc., Tokyo, Japan), together with shoot biomass. SPAD values provide a reliable proxy for leaf chlorophyll content and enabled repeated measurements on the same plants throughout the experiment, allowing the progression of CL-induced chlorosis to be monitored over time. For QTL mapping, a panel of 50 backcross introgression lines carrying *S. pennellii* LA5240 segments in the LEA genetic background (Torgeman et al., 2024) was grown under CL and control conditions at 170 µmol m⁻² s⁻¹ PPFD from germination for five weeks. Each genotype was represented by four biological replicates per treatment, and plant positions were randomized within growth rooms. CL-induced chlorosis was quantified as the change in chlorophyll content between control and CL conditions, using SPAD measurements taken from the third fully expanded leaf, with two technical measurements per leaf. For each BIL, the difference in mean SPAD values between control and CL conditions was used as the quantitative trait. QTL analysis was performed using approximately 8,000 genome-wide SNP markers, and a single-marker regression-based LOD scan implemented in Python. Genome-wide significance was determined using 1,000 phenotype permutations, and the significance threshold was defined as the 95th percentile of the maximum LOD score obtained across permuted datasets. Genotype-associated and residual variance components were estimated from replicated SPAD measurements, and used to calculate genotype-mean repeatability. The phenotypic variance explained by each QTL was estimated using single-marker regression (R²), as well as a joint linear regression to estimate their combined contribution. The approximate proportion of genotype-associated variance explained was calculated by dividing R² by the estimated repeatability.

### GWAS Experiment

A genome-wide association study was conducted using a panel of 248 tomato accessions representing genetic diversity within *S. lycopersicum* and *S. pimpinellifolium* from the tomato core collection described by (Tieman et al., 2017). Seeds were provided by Prof. Yariv Brotman (Department of Life Sciences, Ben-Gurion University of the Negev, Beersheba, Israel). Plants were grown under CL or a control photoperiod (18 h light / 6 h dark) in controlled-environment chambers. The CL treatment was performed in four sequential batches, and the control treatment in two batches, with one biological replicate per genotype per batch. Plants were randomized within trays, and environmental conditions were kept constant. Phenotyping was performed 21 days after germination. Chlorosis was scored visually on the third fully expanded leaf from the top using a 0-5 scale adapted from (Murage, Sato, et al., 1996) where higher scores indicate more severe chlorosis. Genome-wide association analysis was performed using approximately 2 million single-nucleotide polymorphisms mapped to the SL2.5 tomato reference genome. Leaf color was calculated for each accession as the difference between mean chlorosis scores under CL and control conditions. Association testing was conducted using PLINK v1.9 with a linear model including the top 10 principal components as covariates to account for population structure. Genome-wide significance thresholds were determined using Bonferroni correction (α = 0.05), and quantile-quantile plots were used to assess p-value inflation. Genotype-associated and residual variance components were estimated using ANOVA of chlorosis scores under CL, accounting for experimental batch effects. Broad-sense repeatability on a genotype-mean basis was calculated using these variance components and the four biological replicates per genotype. The phenotypic variance explained by each associated locus was estimated from single-marker regression (R²), and its approximate contribution to genotype-associated variance was calculated by dividing R² by the estimated repeatability

### CRISPR/Cas9 Knockout Lines

CRISPR/Cas9 knockout mutants targeting *CAB13* were generated in two backgrounds: M82 and line 134.. A CRISPR construct containing four guide RNAs targeting *CAB13*: CAAGCATGGCCCATCTCCCA, GAAGGCAACAATCTCTACCC, AACAACTTTCGCGGAACTCA, TAGGAACTATATCCCTTAGG, was cloned into binary vector pAGM and introduced into *Agrobacterium tumefaciens* strain GV3101. Transgenic tomato plants were produced using conventional Agrobacterium-mediated transformation (McCormick, 1991) modified for M82 by Ziva Amsellem (Department of Plant and Environmental Sciences, The Weizmann Institute of Science, Rehovot, Israel) and a Micro-Tom-based protocol adapted for line 134 (Dahan-Meir et al., 2018). Regenerated T□ plants were transferred to soil, and T□ offspring were screened for biallelic knockout mutations using PCR and Sanger sequencing. Mutations were considered knockouts if they introduced frameshifts or premature stop codons. Two independent T□ lines with distinct knockout alleles were selected for each background and used for subsequent phenotyping (Allele sequences are provided in supplementary table 6).

Phenotyping was conducted on six genotypes: M82 wild-type (WT), M82 *cab13*-A/ *cab13*-A, M82 *cab13*-B*/cab13*-B, 134 WT, 134 *cab13*-A/*cab13*-A, and 134 *cab13*-B/*cab13*-B. Plants were grown in either CL or control rooms under 350 PPFD from germination. Each genotype was represented by six biological replicates, and CL injury was assessed after three weeks using SPAD measurements as described for the BIL experiments. Additionally, shoot biomass was measured post-harvest. Two-way ANOVA was used to assess the main effects of light duration and genotype, as well as their interaction. Statistical significance was set at p < 0.05.

### MARS-Seq Analysis

#### Experimental Design and Sampling

Transcriptome profiling was performed using a bulk adaptation of the MARS-seq protocol (Jaitin et al., 2014; Keren-Shaul et al., 2019) on tomato genotypes classified as tolerant or sensitive to CLIC. Tolerance was defined as the absence of visible chlorosis after three weeks under CL. Three tolerant (TS-5, TS-608, 134) and four sensitive genotypes (TS-31, TS-68, TS-221, M82) were selected. Plants were grown under CL or control photoperiod conditions at 350 µmol m⁻² s⁻¹ PPFD. Leaf tissue was sampled seven days after germination, prior to the appearance of visible chlorosis in sensitive genotypes. For each biological replicate, three 6-mm leaf discs were collected from the youngest fully expanded leaf of three individual plants and pooled. Samples were flash-frozen in liquid nitrogen and stored at -80 °C. Four biological replicates per genotype per treatment were collected.

#### RNA Extraction and Library Preparation

Total RNA was extracted using a TRI Reagent-based protocol, followed by an ethanol/sodium acetate precipitation step to improve RNA purity. RNA integrity was verified by agarose gel electrophoresis. Libraries were prepared using a bulk adaptation of the MARS-seq protocol, as previously described by Jaitin et al., 2014, and (Keren-Shaul et al., 2019) in which 50 ng of total RNA per sample was barcoded during reverse transcription, pooled, and linearly amplified by in vitro transcription. Library quality and concentration were assessed by Qubit, TapeStation, and qPCR.

#### Sequencing

Pooled libraries were sequenced on an Illumina NovaSeq X Plus platform in paired-end mode (75 bp read 1, 15 bp read 2). Approximately 9-10 million reads per sample were generated, providing sufficient depth for gene-level expression analysis. Read 1 captured the 3′ end of transcripts, while read 2 contained unique molecular identifiers for deduplication.

#### Read processing and quantification

Sequencing data were processed using the User-friendly Transcriptome Analysis Pipeline (UTAP) (Kohen et al., 2019). Adapter trimming was performed with Cutadapt, and reads were aligned to the SL4.0 tomato reference genome using STAR. Gene-level quantification was performed based on the 3′ end of transcripts using HTSeq-count against ITAG4.0 annotations, with UMI-based deduplication. Genes with fewer than five reads in all samples were excluded.

#### Differential expression and multivariate analysis

Read counts were normalized and analyzed using DESeq2. Global transcriptional variation was assessed by principal component analysis followed by permutational multivariate analysis of variance (PERMANOVA) using Bray-Curtis dissimilarities with 9,999 permutations. Homogeneity of dispersion was verified prior to PERMANOVA, and only comparisons meeting this criterion were retained. Differential expression analyses included: (i) a genotype-controlled test of the main effect of light treatment (∼ genotype + treatment); (ii) a pooled comparison between tolerant and sensitive genotypes (∼ treatment + group); (iii) a genotype-controlled tolerance group × light treatment interaction tested by likelihood-ratio test; and (iv) comparisons between tolerant and sensitive genotypes within each light regime.

#### Growth measurements

Shoot biomass was measured for plants used in the transcriptome analysis after four weeks of growth under CL or control conditions. This resulted in 12 biological replicates per genotype and light regime. Differences in shoot biomass between conditions were evaluated for each genotype using two-tailed *t*-tests, with statistical significance set at *p* < 0.05.

## Results

### Continuous light-induced chlorosis (CLIC) tolerance maps to two wild-derived loci in backcross introgression lines

To investigate the genetic basis of CLIC tolerance, we first focused on the wild accession *S. pennellii* (LA5240). We screened a set of 50 backcross introgression lines (BILs) carrying defined *S. pennellii* introgressions in the *LEA* (*S. lycopersicum*) background (Torgeman & Zamir, 2023). This panel provides broad coverage of the *S. pennellii* genome, enabling the association of reduced CLIC with specific introgressed genomic regions.

Although tolerance to CL has been reported for other *S. pennellii* accessions, the responses of both LA5240 and *LEA* to CL had not previously been characterized. To validate the parental responses, *LEA* and *S. pennellii* LA5240 plants were grown under CL and a control photoperiod at two light intensities. At 350 µmol m⁻² s⁻¹ PPFD under CL, *LEA* plants developed extensive leaf necrosis, preventing reliable estimation of leaf chlorophyll content using Soil Plant Analysis Development (SPAD) measurements as described in Methods (Fig. 1A); therefore, subsequent analyses focused on plants grown at 170 µmol m⁻² s⁻¹ PPFD. Under these conditions, *LEA* exhibited a significant reduction in SPAD values after five weeks of CL, indicative of chlorosis, whereas *S. pennellii* LA5240 maintained stable SPAD values (Fig. 1C). Both genotypes showed reduced growth under CL, with significant decreases in shoot biomass (Fig. 1B, C). These results indicate that *LEA* is sensitive to CL, exhibiting both chlorosis and growth inhibition. In contrast, *S. pennellii* LA5240 remained free of chlorosis and could thus be considered as tolerant to CLIC. However, despite its CLIC tolerance, LA5240 exhibited a strong reduction in growth, indicating that chlorosis is only one of the CL syndromes.

**Figure 1.**
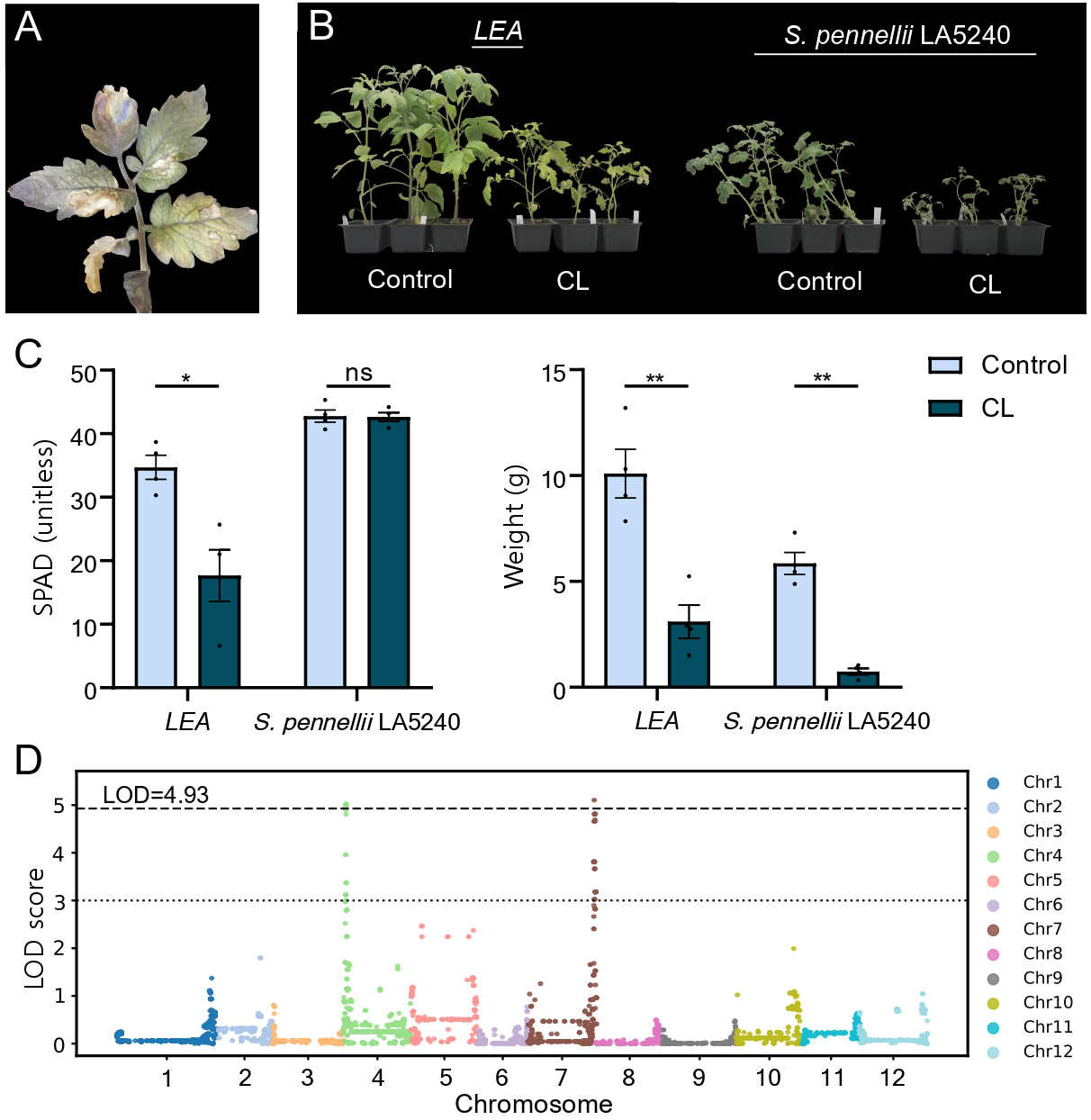
Physiological responses to continuous light and genetic loci associated with tolerance. A) Representative leaf from *S. lycopersicum* cv. LEA grown under continuous light at 350 µmol m⁻² s⁻¹ PPFD, showing extensive necrotic lesions. B) Representative plants of LEA and *S. pennellii* LA5240 grown under control (18 h light / 6 h dark) or CL conditions at 170 µmol m⁻² s⁻¹ PPFD. LEA exhibits visible chlorosis under CL, whereas *S. pennellii* LA5240 maintains green foliage despite reduced growth. C) Bar plots show mean values ± standard error for chlorophyll content (SPAD units) and shoot weight (g) after five weeks of growth under continuous light (24h) or control conditions (18h light / 6h dark) at 170 µmol m⁻² s⁻¹. Statistical significance was assessed using t-tests: ns = not significant; * p < 0.05; ** p < 0.01. D) LOD scores calculated across ∼8000 SNP markers (relative to the SL2.5 reference genome) using delta SPAD values. Alt text: Multipanel figure showing tomato leaves and plants under different light treatments, bar graphs comparing chlorophyll content and shoot biomass, and a genome-wide plot of quantitative trait locus mapping results.

We next screened the 50 BILs panel under identical growth conditions. Chlorophyll content was assessed by SPAD measurements after five weeks of treatment, and CLIC tolerance was defined as the absence of a significant reduction in SPAD values under CL relative to the control condition. Six BILs met this criterion, maintaining SPAD values under CL comparable to their control values. In contrast, the majority of lines exhibited significant reductions in SPAD, similar to the *LEA* parent (Supplementary Fig. S1).

To identify genomic regions associated with CLIC tolerance, we performed QTL mapping using the difference in SPAD values between control and CL conditions for each line. Genome-wide significance was assessed using 1,000 phenotype permutations and was defined as the 95th percentile of the maximum LOD score obtained across the permuted datasets. This threshold corresponded to LOD ≥ 4.93. This analysis identified significant markers on chromosomes 4 and 7 (Fig. 1D). To define broader candidate intervals around these signals, we considered all linked markers within each region with LOD ≥ 3. This defined one candidate locus on chromosome 4 (positions 1,493,645–2,475,979, SL2.5), spanning approximately 1 Mb and containing 101 annotated genes. A second locus was identified on chromosome 7 (positions 65,260,592–66,509,960), encompassing 177 annotated genes, including *CAB13*, a gene previously implicated in CL tolerance in wild tomato accessions (Velez-Ramirez et al., 2014).

Genotype-mean repeatability of SPAD reduction (control − CL) in the BIL population was estimated at 0.837. The lead markers on chromosomes 4 and 7 explained 38.9% and 40.0% of the phenotypic variance, respectively, and showed a moderate correlation (r = 0.385). Together, the two markers explained 52.3% of the phenotypic variance, corresponding to an approximate 62.5% of the genotype-associated variance.Among the six tolerant BILs, three carried *S. pennellii* introgressions at both loci (p-680-1, p-1212-2, p-1113-2), two carried an introgression at only one locus (p-1181-1, p-1211-1), and one tolerant line lacked wild introgressions at either locus (p-564-1) (See Torgeman & Zamir, 2023 for coordinates description and genotyping information). This pattern supports the presence of genetic factors beyond CAB13 that can modulate sensitivity to CLIC.

### *CAB13* knockout does not alter CLIC or growth responses in cultivated tomato backgrounds

To directly test whether *CAB13* contributes to CL responses in cultivated tomato backgrounds, we generated *cab13* knockout mutants in two contrasting *Solanum lycopersicum* genetic backgrounds: line 134, which lacks the sensitivity-associated *CAB13* promoter deletion, and M82, a widely used CLIC-sensitive cultivar that carries this deletion (Velez-Ramirez et al., 2014). Line 134 was bred in our laboratory, as described in the Methods. The sequence of both cultivars surrounding the reported deletion is provided in Supplementary Table 1.

Wild-type plants and homozygous *cab13* knockout lines were grown from germination under CL or control conditions for three weeks at 350 µmol m⁻² s⁻¹. Two independent *cab13* mutant alleles were analyzed per genetic background (Fig. 2). Consistent with the absence of the sensitivity-associated promoter deletion, wild-type line 134 showed no visible chlorosis and no significant reduction in SPAD values under CL, confirming its CLIC tolerant phenotype. In contrast, wild-type M82 exhibited pronounced chlorosis accompanied by significant reductions in SPAD values. These contrasting chlorosis responses were also reflected in growth. Line 134 maintained shoot biomass under CL, whereas M82 showed a significant reduction.

**Figure 2.**
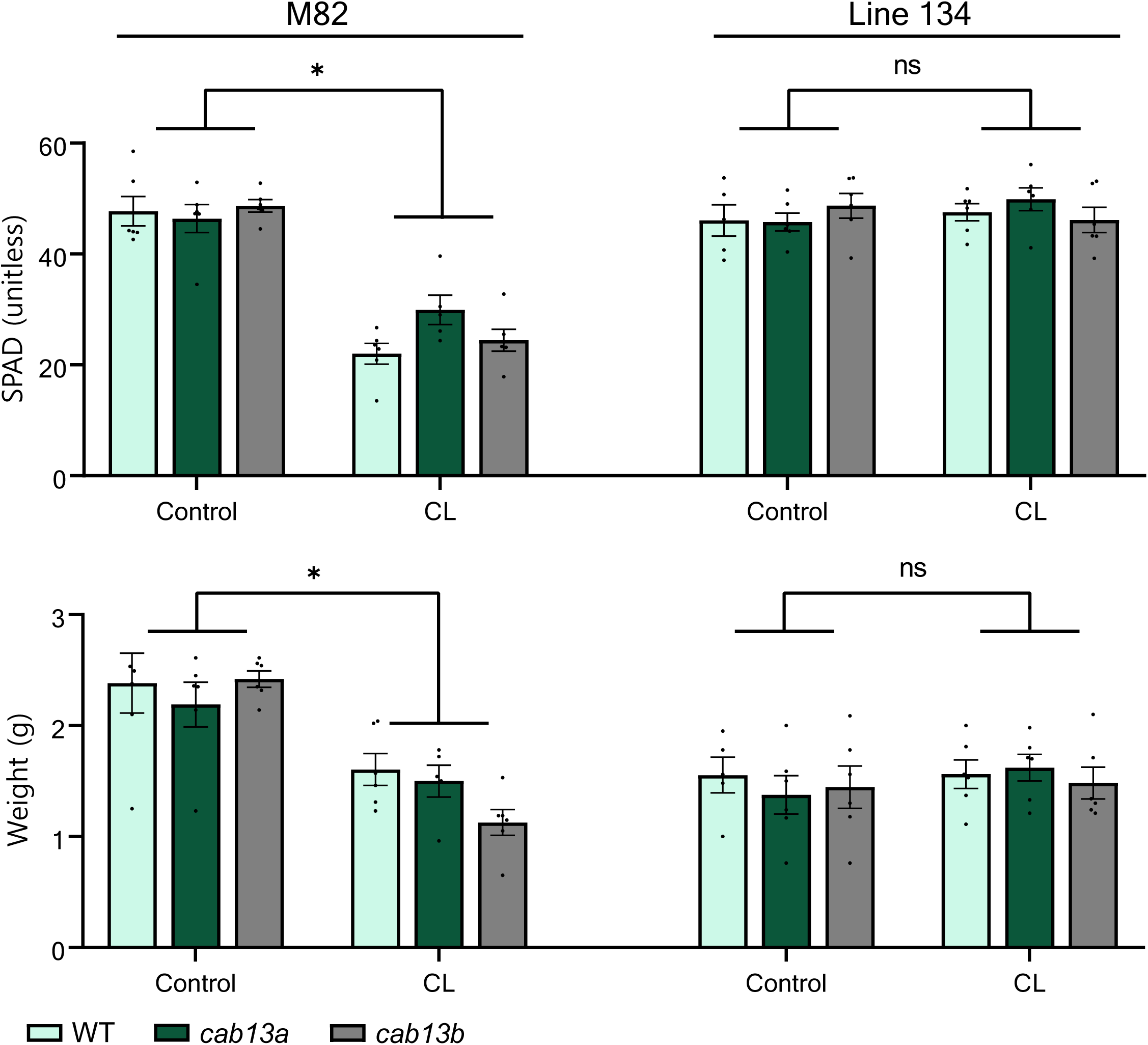
Effect of *CAB13* knockout on shoot weight and chlorophyll content under continuous light and control conditions. Shoot weight (bottom) and chlorophyll content (SPAD, top) of WT and *cab13* homozygous knockout lines in the M82 (left) and line 134 (right) genetic backgrounds grown under control (18 h light/6 h dark) or continuous light (24 h) conditions. Bars represent mean ± SE with individual biological replicates shown as points. Data were analysed using two-way ANOVA with genotype and light treatment as factors. No significant effects of genotype or genotype × light treatment interaction were detected for either trait in either genetic background (p > 0.05). A significant main effect of light treatment was observed only in M82 (p < 0.05). Alt text: Bar graphs comparing chlorophyll content and shoot biomass in wild-type and *CAB13* knockout tomato lines under continuous light and control conditions, with individual biological replicates and statistical annotations.

Mutation in *CAB13* did not alter CL responses in either background. In M82, *cab13* mutants displayed chlorosis severity and biomass reduction comparable to wild-type plants, indication that *CAB13* loss of function did not exacerbate the sensitive phenotype. Similarly, *cab13* mutants in the CLIC tolerant line 134 were indistinguishable from wild-type plants under CL. Together, these results indicate that *CAB13* loss of function does not measurably alter CLIC or shoot biomass responses in either cultivated background tested. Thus, although *CAB13* remains a candidate within the *S. pennellii*-derived chromosome 7 QTL, the previously proposed *CAB13*-dependent model of CL tolerance (Velez-Ramirez et al., 2014) cannot be directly generalized to cultivated backgrounds.

### GWAS identifies two loci on chromosome 1 associated with CLIC severity in cultivated tomato

To identify genetic factors affecting CLIC severity within a cultivated tomato background, we examined chlorosis responses across a panel of 240 *Solanum lycopersicum* and 8 *Solanum pimpinellifolium* accessions used for GWAS (see Materials and Methods). Substantial variation in chlorosis severity was observed among lines grown under CL, ranging from the absence of visible chlorosis to severe leaf yellowing. Chlorosis was visually scored on a scale from 0 to 5, where higher scores indicate more severe chlorosis, based on the visual scoring method described by Murage, Watashiro, et al., 1996. This approach enabled rapid phenotyping of a large number of accessions and captured overall CLIC severity across the leaf. To relate visual scoring to chlorophyll content, we measured both visual chlorosis score and SPAD reduction in a subset of genotypes. This comparison showed a clear relationship between visual score and SPAD-based chlorophyll loss (Supplementary Fig. S2). The distribution of visual chlorosis scores across the panel (Supplementary Fig. S3) revealed broad quantitative variation in CLIC severity, rather than a simple binary tolerant/sensitive response.

Using chlorosis scores normalized as the difference between CL and control conditions (CL-Control), we performed genome-wide association mapping across the panel as described in the Methods. The Manhattan plot summarizes association signals across all 12 tomato chromosomes (Fig. 3A). Based on a Bonferroni-corrected significance threshold (α = 0.05), two loci on chromosome 1 exceeded the genome-wide threshold. Each locus explained approximately 5% of the phenotypic variance in chlorosis severity. Genotype-mean repeatability was estimated at 0.756, yielding an approximate contribution of 6.6% to the genotype-associated variance per locus.

**Figure 3.**
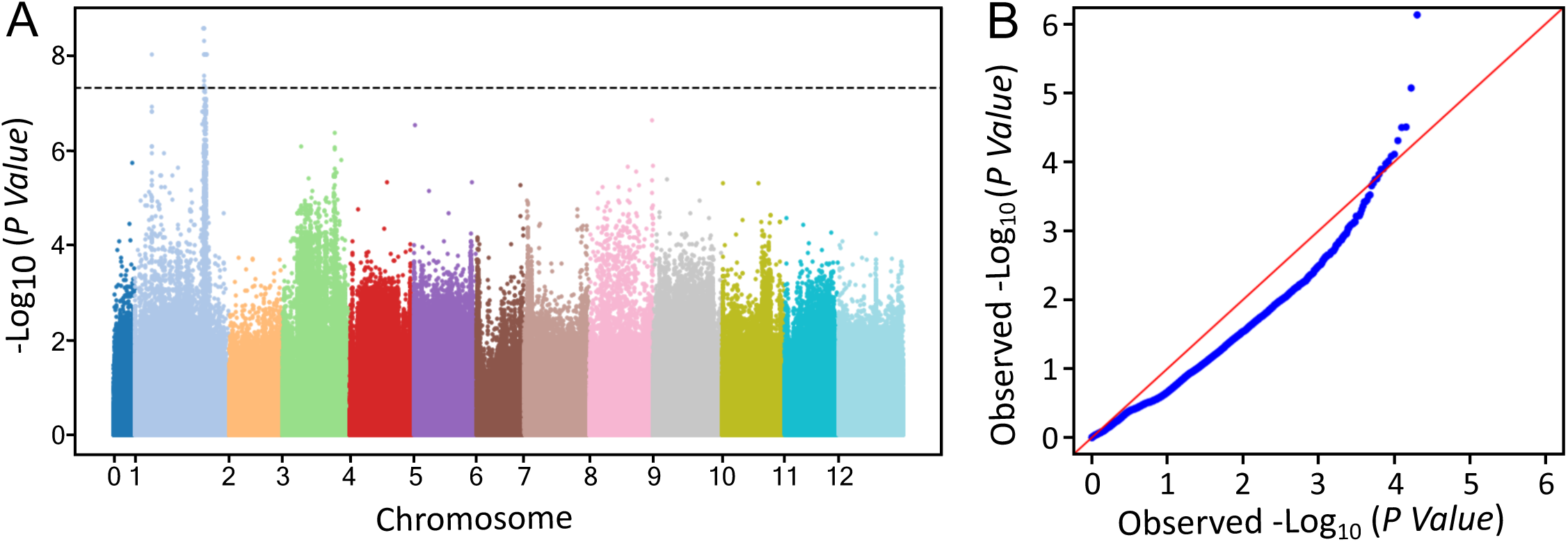
Results of the genome-wide association study (GWAS) for CLIC tolerance in tomato. A) Manhattan plot showing the -log_10_(p-value) of association for ∼2 million SNPs across all 12 tomato chromosomes and the chloroplast genome (Chr 0). The dashed horizontal line represents the genome-wide significance threshold based on Bonferroni correction (α = 0.05). Two loci on chromosome 1 surpassed this threshold. B) Quantile-quantile (QQ) plot comparing observed and expected -log_10_(p-values). Most points lie slightly below the diagonal, indicating mild underinflation, while the tail above the line suggests the presence of true associations. Alt text: Manhattan plot displaying genome-wide associations with chlorosis severity across tomato chromosomes, alongside a quantile-quantile plot comparing observed and expected association values.

To further define these regions, we first identified core loci defined by contiguous SNPs surpassing the genome-wide Bonferroni-corrected significance threshold (α = 0.05). To extend these loci and capture additional potentially linked variants, we expanded each region to include adjacent SNPs that passed a less conservative false discovery rate (FDR) threshold of 0.05. Using this approach, we defined two candidate regions: a 105-kb interval between positions 17,910,627 and 18,015,649 (SL.2.5) containing two annotated genes, and a broader 2.95-Mb interval between positions 71,809,307 and 74,758,291 (SL.2.5) containing 105 annotated genes. A quantile-quantile analysis of the results suggests slight deflation of test statistics, consistent with conservative association testing, with the upper tail deviating from expectation consistently with the presence of potential true associations (Fig. 3B).

Among the genes located within the two associated regions, nine are annotated as subunits of NAD(P)H-quinone oxidoreductase, also known as NADPH dehydrogenase, a component of the chloroplast electron transport chain involved in redox regulation (Ma et al., 2021). Given the size of the candidate intervals and the potential for linkage disequilibrium, further fine-mapping and functional analyses will be required to identify the causal variants underlying variation in CLIC tolerance. Notably, neither of the loci identified by QTL mapping in the wild-derived *S. pennellii* introgression population, including the *CAB13* locus, which has previously been implicated in CL tolerance in wild tomato species, was detected in this genome-wide association study. The absence of the *CAB13* locus is also consistent with our knockout analysis in two *S. lycopersicum* backgrounds, in which loss of *CAB13* did not alter CLIC responses under CL. Together, these findings suggest that CLIC tolerance can be mediated by different genetic factors in different tomato genetic backgrounds.

### Transcriptional analysis of CL-tolerant and sensitive lines grown under CL or 18 h light / 6 h dark

To further characterize molecular differences underlying CLIC responses, we compared gene expression profiles between tolerant and sensitive tomato lines. The analyses used below are aimed at testing various approaches and hypotheses, and to zoom in on specific candidate genes. For example, we first used a PCA approach to identify in an unbiased manner, the main factors that determine transcriptional CLIC response. Then, we asked whether the difference between resilient and sensitive lines correlates with the transcription of genes induced by continuous light or with the activity of non-induced genes.

Seven lines were selected; five, from the GWAS panel based on their extreme chlorosis phenotypes and the stability of their responses across biological replicates (Supplementary table 2); two tolerant lines (TS-5 and TS-608) and three sensitive lines (TS-31, TS-68, and TS-221); in addition two lines were included in the analysis, #134 and M82, which were identified as CLIC-tolerant and CLIC-sensitive, respectively, in the experiment described above. Notably, sequencing of the *CAB13* promoter and coding region in these lines revealed that all, except for line 134, carried the same deletion-containing allele reported in the literature (Velez-Ramirez et al., 2014), regardless of their CL tolerance phenotype (Supplementary Table 1). This further indicates that the *CAB13* promoter deletion alone cannot explain variation in CLIC tolerance among cultivated tomato lines.

Transcriptome profiling was performed using MARS-seq (Jaitin et al., 2014; Keren-Shaul et al., 2019) on mRNA extracted from leaves of plants grown under CL and control photoperiod conditions (see Materials and Methods). This approach enables robust, high-throughput quantification of gene expression across multiple genotypes and treatments.

To assess global transcriptional differences, we first conducted principal component analysis (PCA) on normalized gene expression values. The first principal component (PC1) separated samples by light treatment, accounting for 51.2% of the total variance, with a clear distinction between continuous light and control conditions (Fig. 4). Within the continuous light-treated samples, tolerant and sensitive genotypes formed distinct clusters, with additional separation along PC2, which explained 14.7% of the variance. These patterns were confirmed by permutational multivariate analysis of variance (PERMANOVA), which detected significant main effects of light treatment and tolerance group on global gene expression profiles (*p* = 0.0001 for each). We conclude that the light regime (PC1) has the strongest effect on the transcriptional output, and after it the tolerance group (PC2). In order to test whether the CLIC could be explained by CL-induced genes, we tested the interaction between the light treatment and the tolerance group using a genotype-controlled DESeq2 model with a likelihood-ratio test. Of the 14,434 genes included in the analysis, 2,337 showed a significant main effect of light treatment after accounting for genotype-specific differences (FDR ≤ 0.05), while 3,276 differed significantly between the tolerant and sensitive groups (FDR ≤ 0.05). However, no genes showed a significant tolerance group × light treatment interaction after multiple-testing correction. These results suggest that CLIC sensitivity is not explained by a broad, shared CL-induced transcriptional program that consistently distinguishes tolerant from sensitive genotypes. Full results are provided in Supplementary Table 4.

**Figure 4.**
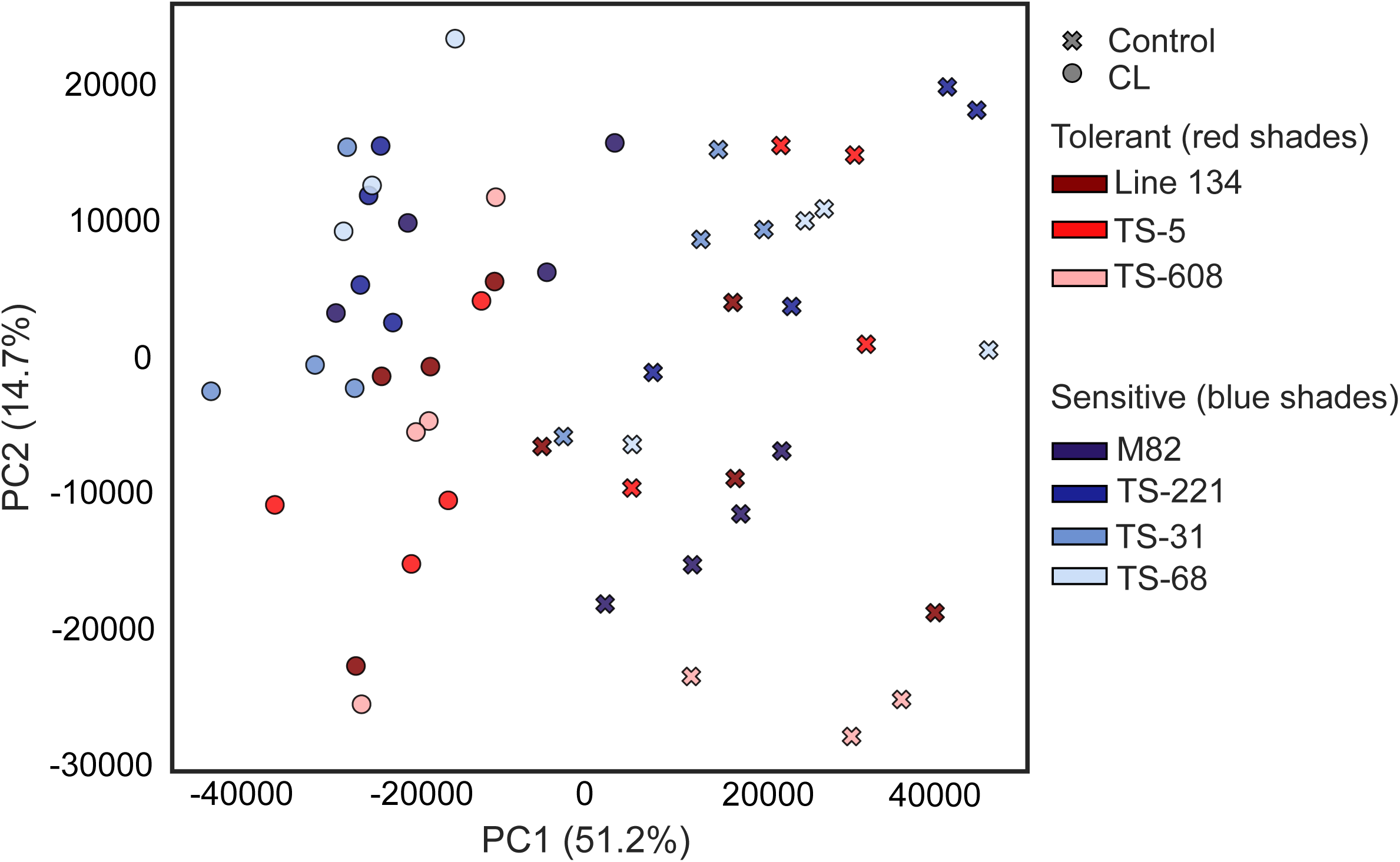
Principal component analysis (PCA) of gene expression across genotypes and treatments. PCA of normalized gene expression values from MARS-seq samples. Each point represents one biological replicate. The first two principal components (PC1 and PC2) are shown, explaining 51.2% and 14.7% of the total variance, respectively. Shapes indicate photoperiod conditions, while colors represent genotypes. Tolerant lines are shown in red shades, and sensitive lines in blue shades. The plot illustrates a clear separation between CL and control treatments along PC1, as well as distinct clustering of tolerant and sensitive lines under CL conditions along PC2. Alt text: Principal component analysis scatterplot showing gene expression profiles of tomato genotypes under continuous light and control conditions, with different colors and symbols representing genotypes and treatments.

Because of the lack of interaction (Light treatment X Tolerance group), we compared gene expression between tolerant and sensitive lines under both CL and control conditions. This analysis identified 33 genes that were differentially expressed between the two groups in both light regimes. These genes are shown in a heatmap (Fig. 5) displaying log □ fold changes relative to the sensitive control group. The expression patterns reveal consistent differences between tolerant and sensitive genotypes, with minimal variation between CL and control conditions within each group, indicating baseline transcriptional differences between the two phenotypic classes. Solyc gene identifiers are shown in Fig. 5, and full ITAG4.0 annotations are provided in Supplementary Table 3. In addition to the 33 DEGs between tolerant versus sensitive lines, it is conceivable that each line exhibits a different set of genes affecting the tolerance or sensitivity phenotype. Here, we focused on the main and shared responses.

**Figure 5.**
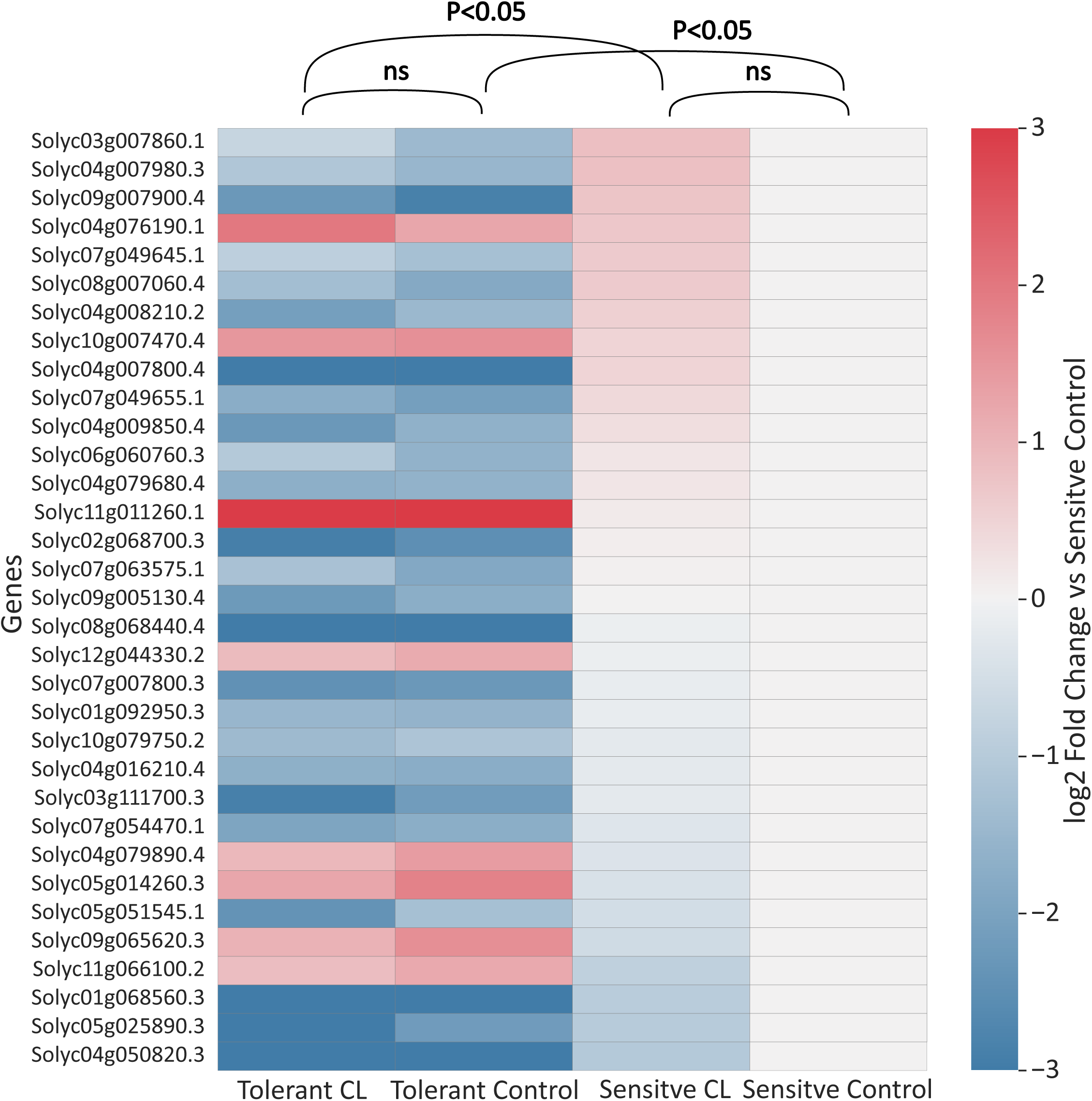
Heatmap showing 33 genes with consistent differential expression between tolerant and sensitive lines under both CL and control conditions. Genes were selected based on significant expression differences between tolerant and sensitive groups in both conditions (FDR ≤ 0.05, ns-non significant). Expression values are represented as log_2_ fold changes relative to sensitive control samples. The heatmap is sorted by the log_2_FC in the sensitive CL group. Blue indicates lower expression and red indicates higher expression relative to the sensitive control. Alt text: Heatmap displaying relative expression levels of 33 genes across chlorosis-tolerant and sensitive tomato groups under continuous light and control conditions, using a blue-to-red color scale.

Notably, three of the baseline differentially expressed genes are located within the chromosome 4 locus identified in the BIL mapping experiment: Solyc04g007800.4, encoding a calcium-dependent lipid-binding (CaLB domain) protein; Solyc04g007980.3, encoding a 2-oxoglutarate and Fe(II)-dependent oxygenase; and Solyc04g008210.2, encoding *ETAG-A3*. In contrast, *CAB13* (Solyc07g063600), showed stable expression across all genotypes and treatments in our dataset. Similarly, none of the genes located within the GWAS-identified loci on chromosome 1 were detected as differentially expressed in the transcriptomic analyses.

### Reduced CLIC is associated with maintenance of shoot biomass in selected *S. lycopersicum* lines

Plants sampled for RNA extraction were kept and grown under the same conditions for 4 weeks. At the end of the experiment, shoot fresh weight was measured as a short-term vegetative performance trait. As shown in Figure 6, in all tolerant lines, shoot weight did not significantly differ between CL and control treatments, indicating that CL did not inhibit growth. In contrast, all sensitive lines exhibited a significant reduction in biomass under CL. However, the absence of increased biomass under CL in tolerant lines also implies that these plants do not take advantage of the prolonged photoperiod into enhanced growth.

**Figure 6.**
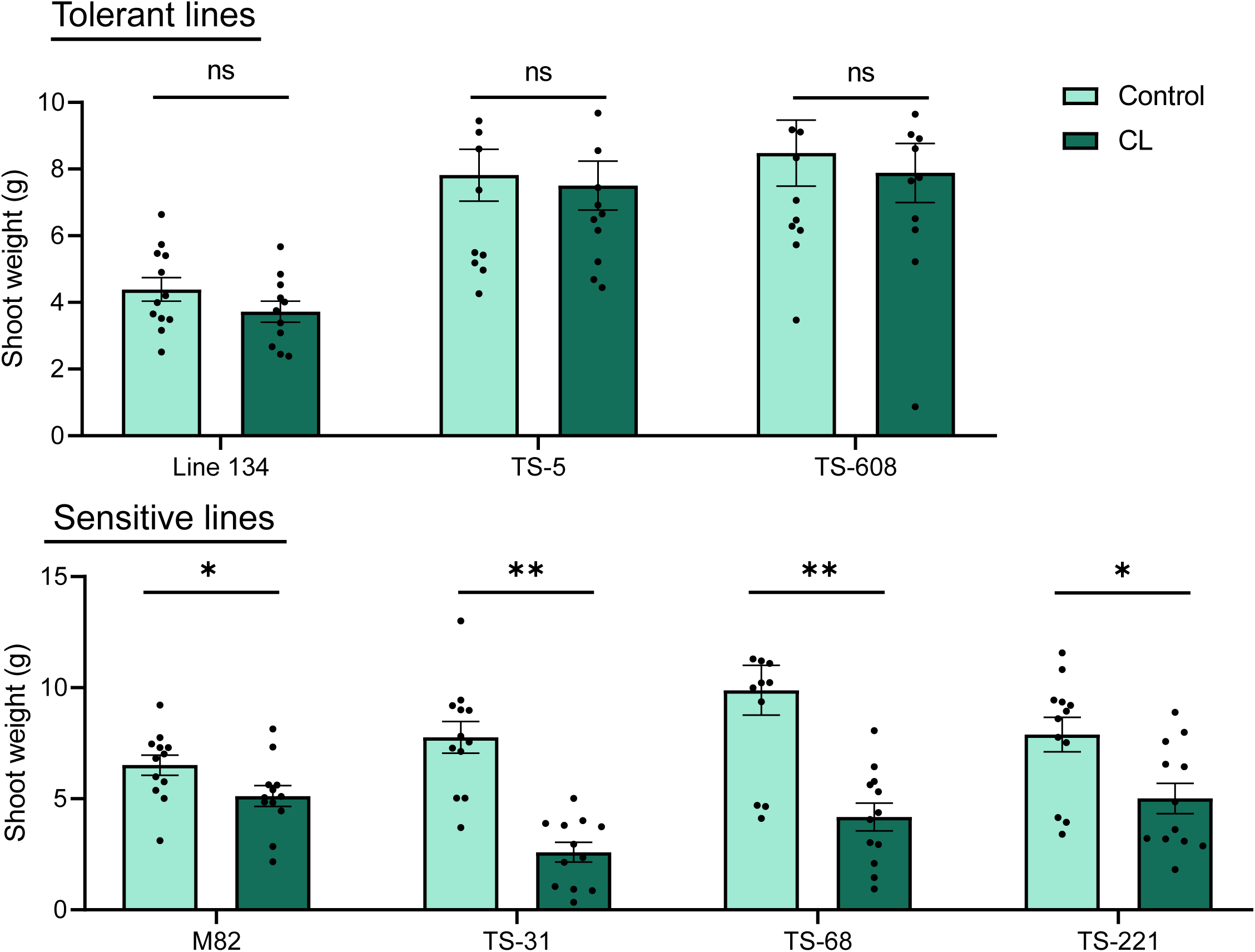
Shoot biomass under control and CL conditions in tolerant and sensitive tomato lines. Bar plots show the mean shoot weight (g) ± standard error for each line after 4 weeks of growth, based on 12 biological replicates, of tolerant (top row) and sensitive (bottom row) lines. Individual data points are overlaid. P-values were calculated using two-sided t-tests (ns = not significant; * p < 0.05; ** p < 0.01). Alt text: Bar graphs comparing shoot biomass across chlorosis-tolerant and sensitive tomato lines under continuous light and control conditions, with individual replicate measurements and statistical significance annotations.

## Discussion

This study aimed to elucidate the genetic basis of tomato tolerance to continuous light-induced chlorosis (CLIC), a major symptom of CL sensitivity and an important limitation for the use of prolonged illumination, a condition of increasing relevance for optimizing productivity in controlled environments such as vertical farming systems. Because CL-induced symptoms such as chlorosis, epinasty, and reduced biomass accumulation can be at least partially uncoupled, we focused on CLIC as a distinct and quantifiable trait. Using a BIL population derived from the wild species *Solanum pennellii* LA5240 and the CLIC-sensitive cultivated line *LEA*, we identified two wild-derived loci associated with reduced chlorosis under continuous illumination. One of these corresponds to the previously mapped CAB13 locus (Velez-Ramirez et al., 2014). To determine whether similar or distinct genetic factors contribute to tolerance within cultivated tomato, we next conducted a *CAB13* knockout analysis, and a GWAS across diverse *Solanum lycopersicum* and *Solanum pimpinellifolium* accessions. The GWAS revealed new loci associated with CL responses that did not overlap the BILs-mapped loci, while *CAB13* knockout did not alter CLIC responses in the tested cultivated backgrounds. Finally, to explore transcriptional mechanisms associated with tolerance, we performed a MARS-seq transcriptome profiling of tolerant and sensitive genotypes grown under CL and control conditions. Together, these complementary approaches reveal that CLIC tolerance in tomato is a complex trait that can arise through distinct genetic loci and regulatory strategies depending on the genetic background, while highlighting multiple candidate genes linked to CL responses.

### GWAS reveals complex control of CLIC tolerance potentially linked to photoprotective pathways

The distribution of chlorosis level across the GWAS panel revealed a continuous range of injury severity under CL. This pattern is characteristic of quantitative traits, typically controlled by multiple genes of small effect (Crouch & Bodmer, 2020). In our analysis, two loci on chromosome 1 showed significant associations with chlorosis score, each explaining approximately 5% of the total phenotypic variation. Such effect sizes are consistent with polygenic traits detected in GWAS and support the hypothesis that CLIC tolerance is a complex trait regulated by several genetic components rather than a single major gene. A particularly compelling set of candidate genes in a significantly associated locus includes nine encoding subunits of the NAD(P)H-quinone oxidoreductase (*NDH*) complex. This enzyme complex is an integral component of the chloroplast electron transport chain and plays a key role in maintaining redox balance under fluctuating light conditions (Ma et al., 2021). The *NDH* complex contributes to photoprotection by mediating cyclic electron transport around photosystem (PS) I, dissipating excess excitation energy. This process indirectly protects PSII from photooxidative stress. While our data do not establish a causal role for this pathway in CL tolerance, its potential relevance is supported by previous work showing that the redox state of the primary quinone electron acceptor in PSII is a critical determinant of photodamage, which in turn leads to chlorosis, as observed in CL-induced injury (Melis, 1999). Accumulated ROS irreversibly damage the D1 protein of PSII, and the plant’s physiological state depends on the balance between the rate of such damage and the capacity for repair. This proposed mechanism is further supported by our transcriptomic analyses, which revealed consistently higher expression of Solyc09g065620.3, encoding *chlorophyllase*, in tolerant lines compared to sensitive ones (Fig. 6). *Chlorophyllase* is the first enzyme in the chlorophyll catabolic pathway and has been implicated in PSII repair and long-term acclimation to high light conditions by facilitating D1 protein degradation (Hu et al., 2021). In Arabidopsis, overexpression of *chlorophyllase* enhances tolerance to high light, whereas loss-of-function mutants exhibit increased sensitivity. Together, these observations highlight candidate processes that require further functional investigation.

### Distinct genetic architectures underlie CLIC tolerance in wild and cultivated tomato

Our GWAS identified CLIC-tolerance-associated loci distinct from those detected in the QTL analysis of the BIL population, which were located on chromosomes 4 and 7. Suggesting that tolerance may arise from different genetic mechanisms in different species. This points to the possibility that *S. pennellii* harbors unique alleles absent from the *S. lycopersicum* core collection. The chromosome 7 locus contains *CAB13*, a gene previously implicated in CL tolerance in wild tomato species (Velez-Ramirez et al., 2014), and is therefore a strong candidate for the causal variant in this background. The chromosome 4 locus, which has not been previously reported, will require fine-mapping to narrow the candidate list. It remains unclear whether both loci are necessary for tolerance or whether a single locus is sufficient. Future experiments should address this by screening additional BILs that differ only in one of the two introgressed regions. Interestingly, we observed at least one BIL lacking both loci (p-564-1) that nonetheless displayed tolerance, indicating that other loci may also contribute.

To directly test the role of *CAB13* in CLIC tolerance in a cultivated genetic background, we generated knockout mutants in both a tolerant (line 134) and a sensitive background (M82). Across both genetic backgrounds, *CAB13* knockout lines exhibited no significant differences from their respective wild types in any measured parameter under CL. In addition, our sequencing revealed that many lines sharing the same *CAB13* allele with a promoter deletion nonetheless display different CL responses. Together, these results are consistent with our hypothesis that the role of *CAB13* in CL tolerance is genetic-background dependent and cannot be directly generalized from wild-derived backgrounds to cultivated tomato backgrounds.

### Transcriptional responses to continuous light in tolerant and sensitive lines

MARS-Seq profiling of tolerant and sensitive *S. lycopersicum* lines revealed clear transcriptional shifts between CL and control conditions. Principal component analysis also indicated a separation between tolerant and sensitive lines within the CL treatment. This suggests that while CL triggers broad, shared transcriptional changes in both phenotypic groups, there are also common transcriptional patterns that distinguish between tolerant and sensitive lines. This may reflect elevated stress responses in sensitive lines or the activation of protective mechanisms in tolerant lines. However, no genes showed a significant tolerance group × CL interaction, indicating that no consistent tolerance-associated transcriptional response to CL was detected across the tested genotypes, although genotype-specific transcriptional responses may still contribute to CLIC tolerance. Consequently, we examined genes with expression differences between tolerant and sensitive groups, independent of light treatment. This analysis yielded 33 genes with consistently higher or lower expression in tolerant lines. Such baseline differences could represent inherent transcriptional states that drive plants toward tolerance. Among these, *LNK2* (Night Light-Inducible and Clock-Regulated), (Solyc01g068560.3), a circadian clock regulator, had significantly lower expression in the tolerant group, a finding of particular interest given growing evidence that circadian rhythm modulation influences CL injury (Rugnone et al., 2013; Shibaeva et al., 2023; Velez-Ramirez et al., 2017). In Arabidopsis, clock mutants and overexpressing lines exhibit altered growth responses under CL, supporting our observation that circadian genes can modulate the ability to grow under continuous light (Dodd et al., 2005). Solyc04g007800.4, a calcium-dependent lipid-binding (*CaLB* domain) protein, consistently showed lower expression in tolerant lines. This gene lies within the chromosome 4 locus identified in the BIL population, further underscoring its potential relevance. Homologs in Arabidopsis, rice, and cotton have been implicated in abiotic stress and light responses, often acting as negative regulators of stress tolerance (De Silva et al., 2011; Gao et al., 2020; Xiao et al., 2022). Its reduced expression in tolerant lines may therefore contribute to CL resilience.

Importantly, the lack of correlation between GWAS results and the transcription data may be due to the fact that only a few lines, with the CLIC-tolerant and CLIC-sensitive lines phenotypes, were selected for the MARS-seq analysis. It is also possible that the causal SNPs in the GWAS loci influence CLIC tolerance through mechanisms other than transcriptional changes, such as post-translational modification or other regulatory effects.

### Tolerance to CLIC does not necessarily confer growth advantages

An additional observation from our work is that growth rates in genotypes classified as tolerant to CLIC can be affected in markedly different ways under CL. In the MARS-seq panel, comprising only *S. lycopersicum* lines selected following the GWAS screening, tolerant genotypes showed no reduction in shoot biomass after three weeks of CL. In contrast, *S. pennellii* LA5240, which we also classify as tolerant based on the absence of chlorosis, exhibited a significant reduction in biomass under CL. These contrasting responses also support the possibility that tolerance in different genetic backgrounds may have different underlying genetic mechanisms, producing different forms of the tolerance phenotype. These results highlight the lack of a clear definition of CL tolerance, emphasizing the need to distinguish between the absence of visible injury and the ability to sustain growth under prolonged illumination. Notably, in none of the tolerant genotypes identified in this study did plants convert the extended photoperiod into enhanced growth, suggesting that sustaining growth under CL may itself be energetically costly. It is plausible that tolerant plants allocate the additional energy provided by prolonged light primarily toward maintaining physiological stability and preventing injury, rather than toward biomass accumulation.

Overall, our findings support a model in which tolerance to continuous light-induced chlorosis in tomato is a complex trait, manifested through diverse phenotypic outcomes across tomato species and even among distinct *S. lycopersicum* lines, each relying on separate genetic and physiological strategies. By identifying new candidate loci and genes associated with CL responses, this work advances our understanding of the mechanisms underlying tolerance.

## Author contribution

H.H and N.G.I conceived and designed the study, performed the experiments and analyzed the data. H.H wrote the manuscript. N.G.I and A.A.L edited and revised the manuscript. F.M contributed to the design and performed the genome-wide association analyses and their interpretation. C.M.B contributed to the design and execution of the MARS-seq experiment. A.A.L supervised the research, conceived and designed the study and contributed to data interpretation. All authors discussed the results and approved the final version of the manuscript.

## Acknowledgments

We thank Edan Rochsar and Dani Zamir from the Hebrew University of Jerusalem for the BIL collection; Dr. Daniela Ben-Tov and Dana Shoshana Bar-Zvi Mildworf from the Weizmann Institute of Science (WIS) for insightful discussions; Dr. Ira Marton for construction of the CRISPR/Cas9 plasmid used to generate the *CAB13* knockout lines; the Genomics Sandbox and the Bioinformatics Units at the Life Sciences Core Facility (WIS) for their expertise in MARS-seq library preparation and data analysis; Ziva Amsellem and Barak Cohen from the Department of Plant and Environmental Sciences (WIS) for their respective expert advice and support with tomato transformation and tissue culture (Z.A.) and for help with indoor plant growth (B.C.).

The authors acknowledge the use of AI-based tools for assistance with R and Python code development, data visualization, statistical analysis, language editing and translation to English.

## Data availability

The MARS-seq transcriptomic data generated in this study will be deposited in a public repository upon acceptance of the manuscript for publication.

---

**Figure S1. Identification of BILs tolerant to continuous light-induced chlorosis.**

Differences in chlorophyll content (SPAD values) between control (18 h light/6 h dark) and continuous light (24 h) treatments for 50 backcross introgression lines (BILs) and the two parental genotypes (LEA and *S. pennellii* LA5240) grown for 5 weeks at 170 µmol m ² s ¹ PPFD. Bars show mean delta SPAD (Control – CL) per line, sorted from lowest to highest. Statistical significance of differences between control and CL conditions were assessed using t-tests. Six BILs (highlighted on the left) and the *S. pennellii* parent showed no significant differences (ns) and no visible chlorosis, indicating tolerance, whereas all other lines exhibited significant reductions in SPAD values under continuous light (p < 0.05).

Alt text: Bar graph comparing chlorophyll reduction across backcross introgression lines and parental tomato genotypes, with lines ordered by chlorophyll reduction and statistical significance indicated.

**Figure S2. Relationship between visual chlorosis score and SPAD-based chlorophyll reduction under CL.**

Correlation between visual chlorosis scores and SPAD reduction in tomato accessions grown under CL. Each point represents one accession (n = 223); the line represents a linear trend shown for visualization. The association was evaluated using Spearman correlation (Spearman’s ρ = 0.615, p value = 1.26 × 10 ²).

Alt text: Scatterplot illustrating the relationship between visual chlorosis scores and chlorophyll reduction measured using SPAD in tomato accessions, with a fitted linear trend.

**Figure S3. Distribution of normalized chlorosis scores across tomato lines under continuous light.**

Histogram showing the frequency of normalized chlorosis levels, calculated as the difference between the mean score in CL and the mean score in 18h light/ 6h dark (0–5), measured after three weeks in 248 tomato lines. Most lines exhibited mild to moderate chlorosis (scores ∼1–2), while a smaller number showed either severe chlorosis (score >3) or high tolerance with minimal symptoms (score near 0).

Alt text: Histogram showing the frequency distribution of normalized chlorosis scores across tomato accessions grown under continuous light.

