## Supplemental Data 1 for "Multiple genetic routes underlie tolerance to continuous light-induced chlorosis in tomato"

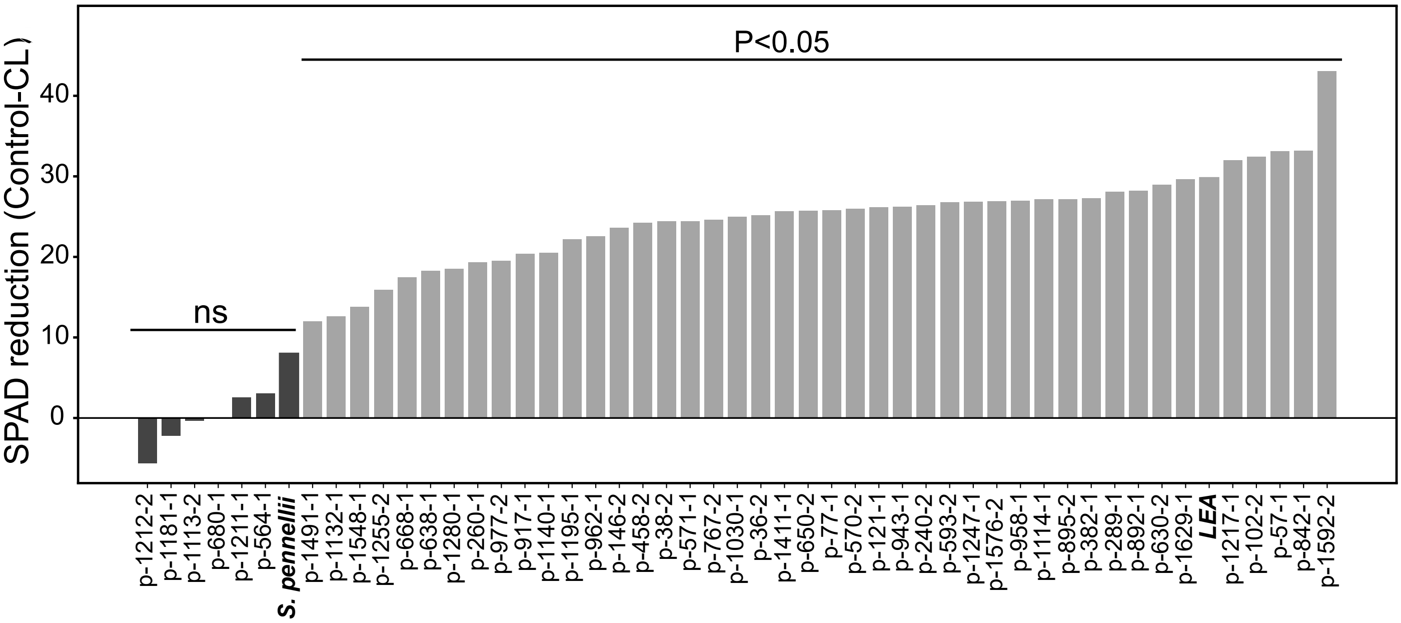


**Figure S1. Identification of BILs tolerant to continuous light-induced chlorosis.** Differences in chlorophyll content (SPAD values) between control (18 h light/6 h dark) and continuous light (24 h) treatments for 50 backcross introgression lines (BILs) and the two parental genotypes (LEA and *S. pennellii* LA5240) grown for 5 weeks at 170 $\mu mol\ m^{-2}\ s^{-1}$ PPFD. Bars show mean delta SPAD (Control – CL) per line, sorted from lowest to highest. Statistical significance of differences between control and CL conditions were assessed using t-tests. Six BILs (highlighted on the left) and the *S. pennellii* parent showed no significant differences (ns) and no visible chlorosis, indicating tolerance, whereas all other lines exhibited significant reductions in SPAD values under continuous light ($p < 0.05$).

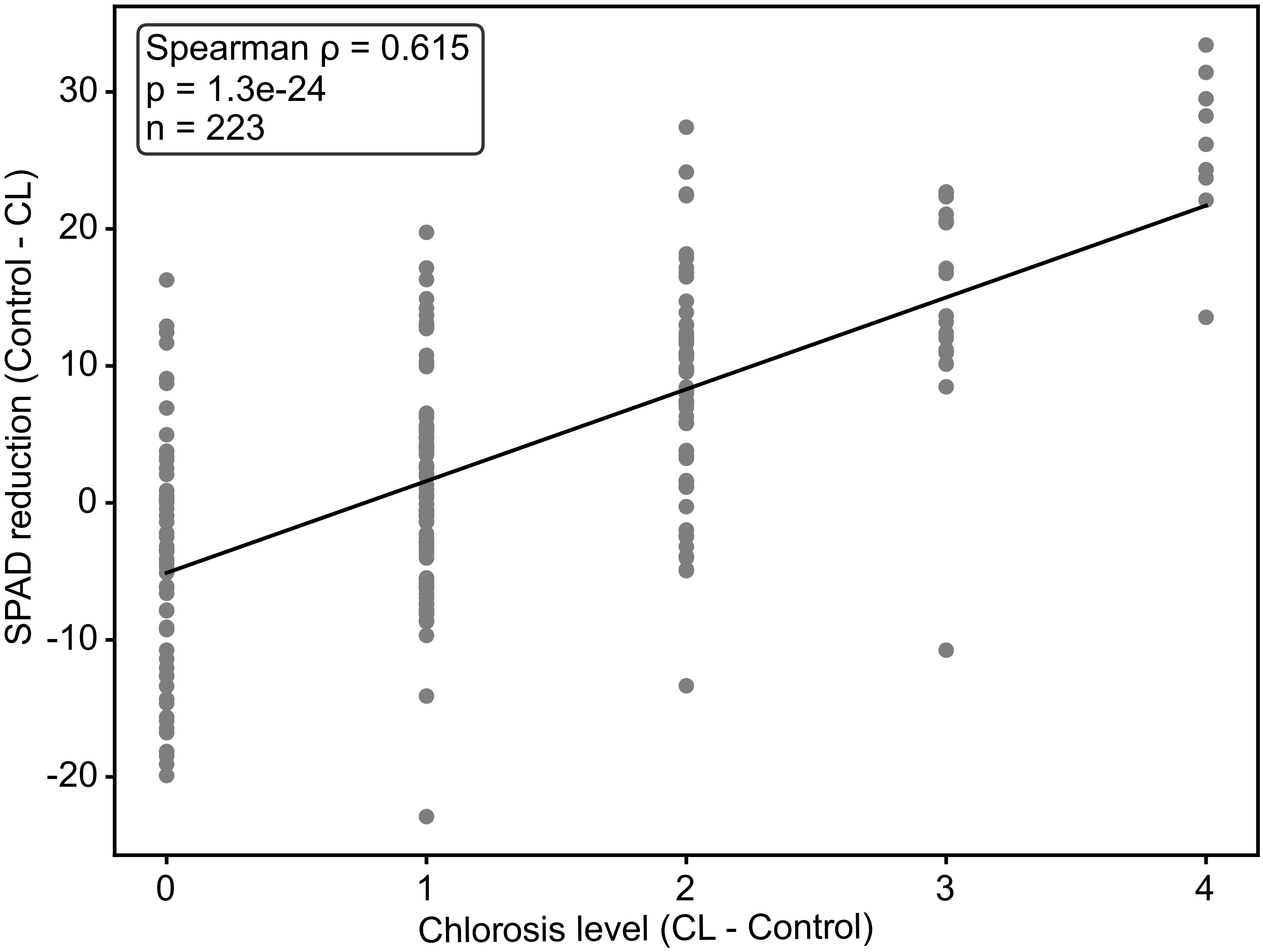


**Figure S2. Relationship between visual chlorosis score and SPAD-based chlorophyll reduction under CL.** Correlation between visual chlorosis scores and SPAD reduction in tomato accessions grown under CL. Each point represents one accession (n = 223); the line represents a linear trend shown for visualization. The association was evaluated using Spearman correlation (Spearman’s $\rho = 0.615$, p value $= 1.26 \times 10^{-24}$).

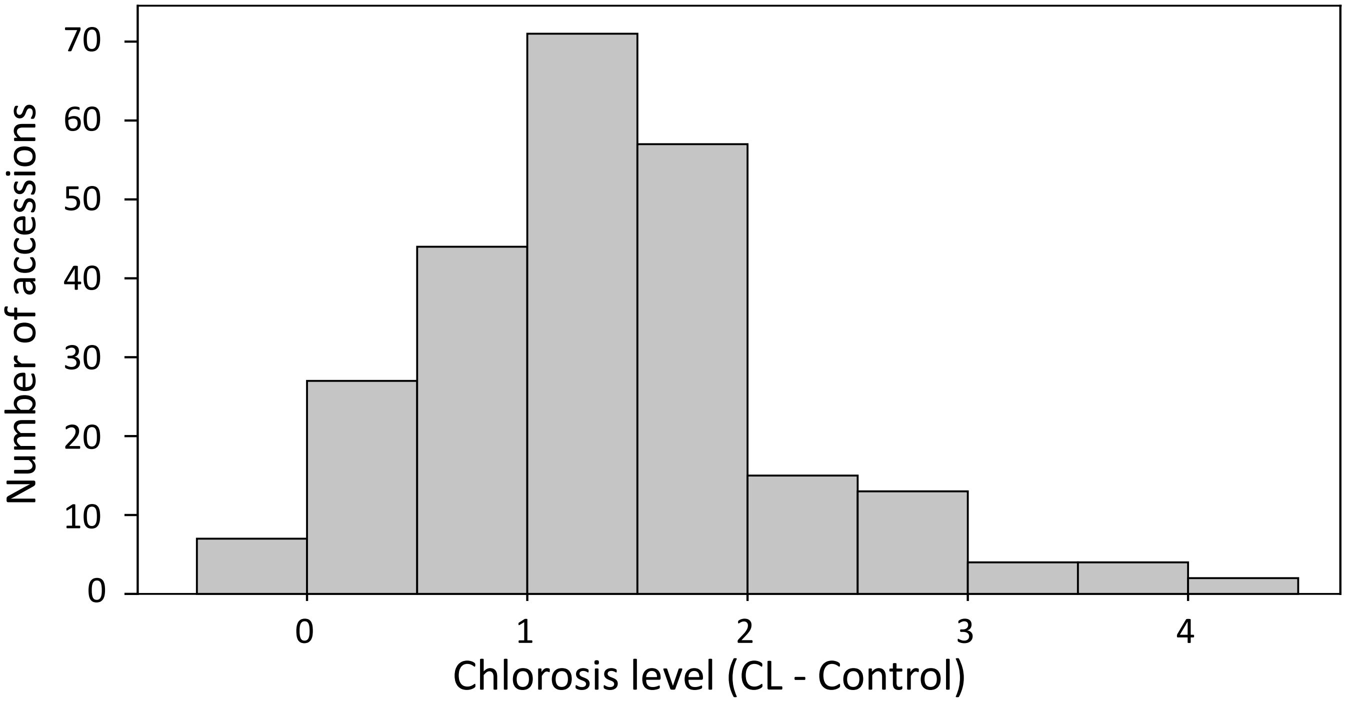


**Figure S3. Distribution of normalized chlorosis scores across tomato lines under continuous light.** Histogram showing the frequency of normalized chlorosis levels, calculated as the difference between the mean score in CL and the mean score in 18h light/ 6h dark (0–5), measured after three weeks in 248 tomato lines. Most lines exhibited mild to moderate chlorosis (scores ~1–2), while a smaller number showed either severe chlorosis (score >3) or high tolerance with minimal symptoms (score near 0).
