## Supplementary Tables 1-3 for "Multiple genetic routes underlie tolerance to continuous light-induced chlorosis in tomato"

**Table S1: Sequence alignment of the *CAB13* promoter region (-57 to -36) showing the deletion associated with continuous light-induced chlorosis sensitivity.**

| Reference | *S. pennellii LA716* | A | C | T | T | A | G | T | G | A | A | A | A | T | T | G | T | G | A | G | G | T | C |
| --- | --- | --- | --- | --- | --- | --- | --- | --- | --- | --- | --- | --- | --- | --- | --- | --- | --- | --- | --- | --- | --- | --- | --- |
|  | Heinz | A | C | T | T | A | - | - | - | - | - | - | - | T | T | G | T | G | A | G | G | T | C |
| Tolerant lines | Line 134 | A | C | T | T | A | G | T | G | A | A | A | A | T | T | G | T | G | A | G | G | T | C |
|  | TS-5 | A | C | T | T | A | - | - | - | - | - | - | - | T | T | G | T | G | A | G | G | T | C |
|  | TS-608 | A | C | T | T | A | - | - | - | - | - | - | - | T | T | G | T | G | A | G | G | T | C |
| Sensitive lines | M82 | A | C | T | T | A | - | - | - | - | - | - | - | T | T | G | T | G | A | G | G | T | C |
|  | TS-31 | A | C | T | T | A | - | - | - | - | - | - | - | T | T | G | T | G | A | G | G | T | C |
|  | TS-68 | A | C | T | T | A | - | - | - | - | - | - | - | T | T | G | T | G | A | G | G | T | C |
|  | TS-221 | A | C | T | T | A | - | - | - | - | - | - | - | T | T | G | T | G | A | G | G | T | C |

**Table S2: Normalized chlorosis scores of tomato lines selected from the GWAS panel for transcriptome profiling**

| Line | Normalized chlorosis score (CL - control) ± standard error |
| --- | --- |
| TS-31 | 3.83 ± 0.96 |
| TS-68 | 3.00 ± 0.82 |
| TS-221 | 2.83 ± 0.59 |
| TS-608 | 0.67 ± 0.38 |
| TS-5 | 0.58 ± 0.39 |

**Table S3: Genes consistently differentially expressed between tolerant and sensitive genotypes across both control and continuous light conditions.**

| Gene ID | Annotation (ITAG4.0) | Tolerant Expression Value Compared to Sensitive |
| --- | --- | --- |
| Solyc01g068560.3 | **protein LNK2 isoform** | Low |
| Solyc01g092950.3 | MADS-box protein | Low |
| Solyc02g068700.3 | Histidine triad (HIT) protein | Low |
| Solyc03g111700.3 | Metallo-hydrolase/oxidoreductase superfamily protein | Low |
| Solyc04g007800.4 | **Calcium-dependent lipid-binding (CaLB domain) family protein** | Low |
| Solyc04g007980.3 | **2-oxoglutarate (2OG) and Fe(II)-dependent oxygenase superfamily protein** | Low |
| Solyc04g008210.2 | **ETAG-A3** | Low |
| Solyc04g009850.4 | 2-oxoglutarate (2OG) and Fe(II)-dependent oxygenase superfamily protein | Low |
| Solyc04g016210.4 | Glycosyltransferase | Low |
| Solyc04g050820.3 | Myo-inositol-1-phosphate synthase | Low |
| Solyc04g079680.4 | Cytochrome P450 | Low |
| Solyc05g025890.3 | Acyl-CoA N-acyltransferases (NAT) superfamily protein | Low |
| Solyc05g051545.1 | EPIDERMAL PATTERNING FACTOR-like protein 1 | Low |
| Solyc06g060760.3 | tonoplast intrinsic protein 2.3 | Low |
| Solyc07g007800.3 | Heptahelical transmembrane protein 1 | Low |
| Solyc07g049645.1 | Benzyl alcohol O-benzoyltransferase | Low |
| Solyc07g049655.1 | Benzyl alcohol O-benzoyltransferase | Low |
| Solyc07g054470.1 | hypothetical protein | Low |
| Solyc07g063575.1 | BnaC01g19540D protein | Low |
| Solyc08g007060.4 | Protein NRT1/ PTR FAMILY 7.3 | Low |
| Solyc08g068440.4 | Lipoyl synthase, mitochondrial | Low |
| Solyc09g005130.4 | ARM repeat superfamily protein | Low |
| Solyc09g007900.4 | Phenylalanine ammonia-lyase | Low |
| Solyc10g079750.2 | BTB/POZ ankyrin repeat protein | Low |
| Solyc03g007860.1 | Protein PAM68, chloroplastic | Low |
| Solyc04g076190.1 | Eukaryotic aspartyl protease family protein | High |
| Solyc04g079890.4 | Thaumatin | High |
| Solyc05g014260.3 | Two-component response regulator | High |
| Solyc09g065620.3 | **Chlorophyllase** | High |
| Solyc10g007470.4 | zinc finger BED domain-containing protein RICESLEEPER 1-like | High |
| Solyc11g011260.1 | GAI | High |
| Solyc11g066100.2 | Heat shock protein 70 | High |
| Solyc12g044330.2 | tonoplast intrinsic protein 2.1 | High |
